# Inflammatory expression scores fall and proliferation-associated scores rise after LINE-1 antisense treatment in progeroid fibroblasts

**DOI:** 10.64898/2026.12.06.771673

**Authors:** Im Soobum, Jong Bhak

## Abstract

**Background:** LINE-1 RNA has been linked to heterochromatin loss and inflammatory signaling. We asked which transcriptional changes accompany LINE-1 antisense treatment within individual progeroid fibroblast lines and whether those changes identify recovery of silencing.

**Methods:** We reanalyzed bulk RNA-seq from progeroid dermal fibroblasts under three conditions, untreated, scrambled antisense oligonucleotide (ASO), and LINE-1-targeting ASO. Six Gene Expression Omnibus (GEO) sample labels defined the paired comparisons. We scored inflammatory, cell cycle, and apoptosis-related expression and used reference heterochromatic promoters to define a chromatin expression proxy. Separate analyses examined drug responses in senescent LF1 fibroblasts and LINE-1 RNA signal in SETDB1-knockout HAP1 cells.

**Results:** Relative to scrambled ASO, all four inflammatory scores fell in every comparison (mean composite change, −0.279 score units). The proliferation-associated score increased by a mean of +1.054. S-phase and G2/M scores rose in all six comparisons (mean changes, +1.61 and +1.78), while CDKN1A and CDKN2A expression fell in all six. Apoptosis-related pathway scores decreased, with mixed changes in individual transcripts. Genes at reference heterochromatic promoters showed no preferential decrease relative to matched genes (relative shift, +0.262 log_2_-normalized units, 95% CI −0.101 to +0.625).

**Conclusions:** LINE-1 antisense treatment was accompanied by lower inflammatory scores and higher cell cycle scores. Bulk RNA-seq provides indirect evidence of a shift toward cycling and leaves actual division and survival rates unresolved. The six GEO labels could not be verified as six independent patients. Whether prior LINE-1 exposure changes how descendants restore locus-specific repression after a common challenge remains a testable hypothesis.

## 1. Introduction

Long interspersed nuclear element-1 (LINE-1, L1) is the only known autonomously mobile transposable element family in the human genome [1]. SIRT6-dependent L1 repression can weaken under stress and with age [2]. Repressive chromatin is restored during genome replication, and the inheritance of parental H3K9me3 helps keep L1 silent during S phase [3]. This creates a reciprocal possibility. If weakening repression allows L1 to escape, its products could feed back on the machinery that normally restores control.

Different L1 products can have different consequences. Della Valle et al. linked L1 RNA to inhibition of the H3K9 methyltransferase SUV39H1 and showed preservation of heterochromatin marks after L1 RNA depletion in progeroid models [4]. Cytosolic L1 complementary DNA (cDNA) can activate type I interferon signaling in senescent cells [5]. L1 expression can also generate DNA damage [6], and persistent DNA damage signaling can sustain secretion of inflammatory factors [7]. Successful insertion adds a physical record to the genome. It is distinct from transient RNA and cDNA production. Reads mapping to L1 can also originate from host-gene read-through or retained introns [8].

Covolution describes a process in which an encounter leaves a persistent record that changes how descendants build the machinery that governs later responses or generates new variants. It extends the idea that retained information can influence the direction of subsequent change [9]. For LINE-1, a candidate record is a locus-specific chromatin pattern that persists through division. The hypothesis is that such a pattern changes how descendants assemble a silencing complex and restore repression under a common challenge at comparable current LINE-1 burden and cell state.

In GSE198675, Della Valle et al. depleted L1 RNA in fibroblasts from people with Hutchinson–Gilford progeria syndrome (HGPS) or Werner syndrome (WRN) [4]. In GSE244265, D’Ordine et al. compared two compounds in replicatively senescent fibroblasts [10]. A previous reanalysis of GSE198675 used correlations in chromosomal gene expression as a proxy for chromatin organization [11]. Here we estimate inflammatory and cell cycle expression changes within deposited sample labels and ask whether genes with independently annotated heterochromatic promoters show preferential repression after ASO. A separate public HAP1 dataset allows an exploratory comparison of L1 RNA signal after loss of a host chromatin regulator.

## 2. Methods

### 2.1 Data and contrasts

GSE198675 contains six progeroid fibroblast sample labels, three per syndrome, each with one library per condition (untreated [NT], scrambled ASO [SCR], and L1-targeting ASO). The series also contains three libraries from one healthy donor. We paired libraries by syndrome and deposited identifier (HGPS 297, 478, 917 and WRN 1, 2, 3). The publication lists patient cell lines without mapping all six RNA-seq labels to unique individuals, so the number of independent patients is unverified. The healthy libraries contributed to normalization, score scaling, and the promoter-matching baseline. Treatment contrasts used the six progeroid labels. Some GEO sample processing descriptions mention a mouse assembly although the assembly field specifies GRCh38. We analyzed the deposited counts with human Ensembl gene identifiers.

GSE244265 contains nine libraries from replicatively senescent LF1 fibroblasts. The groups are the vehicle control (SEN), lamivudine (3TC) and a candidate endonuclease inhibitor labeled AD12 in the deposited count table. The publication, sample titles and GEO treatment protocol identify AD12, while the treatment-characteristic field of all three corresponding sample records (GSM7810138–GSM7810140) identifies AD18, a distinct compound [10]. We retain the deposited group label with this qualification. The LF1 comparisons are exploratory group-level contrasts, with three libraries per group from one cell line.

### 2.2 Inflammatory and proliferation signatures

We mapped Ensembl identifiers to GENCODE v38 gene symbols [12] for the ASO dataset and summed rows sharing a symbol. LF1 counts were supplied by gene symbol and were also summed for duplicate symbols. Within each dataset, median-of-ratios size factors were estimated from genes with nonzero counts in every library. We applied log_2_(normalized count + 1), standardized each variable gene across all libraries in the dataset with its sample standard deviation and averaged the resulting z-scores over each gene set.

The four inflammatory gene sets were the MSigDB v2024.1.Hs Hallmark interferon-α response, interferon-γ response, inflammatory response and tumor necrosis factor α signaling via NF-κB [13]. The exploratory curated SASP set comprised IL6, IL1A, IL1B, CXCL8, CXCL1, CXCL2, CXCL3, CCL2, CCL7, CCL20, CSF2, CSF3, MMP1, MMP3, MMP10, SERPINE1, IGFBP3, IGFBP7, GDF15, ICAM1 and LIF. The proliferation signature was the union of the Hallmark E2F targets and G2/M checkpoint gene sets. Score units depend on the dataset and the genes represented in it.

We report mean paired differences and descriptive 95% t intervals separately for HGPS and WRN (two degrees of freedom per syndrome, assuming independent label differences). LF1 group differences use pooled-variance t intervals (four degrees of freedom). Score intervals are unadjusted across readouts. The signatures, count processing, and chromatin analysis were assembled during exploratory analyses. The pathway scores overlap in biology and may share genes.

For a post hoc inflammatory composite, we averaged the four Hallmark inflammatory scores for each library. We computed paired differences and gave each GEO label equal weight. For L1 ASO minus SCR, we calculated a descriptive 95% t interval, repeated the mean after omitting each label, and enumerated all 64 label-level sign assignments for a two-sided reference p-value. Each sign change applies to the entire paired contrast. This reference calculation assumes independent label differences and a symmetric null distribution. We also compared L1 ASO and SCR with untreated cultures within each label for the inflammatory composite and proliferation score.

### 2.3 Follow-up cell cycle and apoptosis signatures

Using the same log_2_ transformation and gene-wise z-scoring across all 21 libraries, we scored the S-phase and G2/M panels from Tirosh et al. as distributed in Seurat (43 and 54 genes, respectively) [14]. We harmonized three legacy symbols with GENCODE v38 (MLF1IP to CENPU, FAM64A to PIMREG, and HN1 to JPT1). We also scored Hallmark E2F targets and G2/M checkpoint genes separately and examined individual cell cycle and apoptosis-related transcripts. We excluded genes belonging to any of the four cell cycle panels from the Hallmark apoptosis and p53 pathway scores.

We computed L1 ASO minus SCR differences within each GEO label. The exploratory directional criteria were higher S-phase and G2/M scores in at least five of six comparisons, and lower CDKN1A and CDKN2A expression on average and in at least five of six comparisons for each gene. For the apoptosis score, the criterion was a lower mean and decreases in at least five of six comparisons. We report equal-weight means and descriptive 95% t intervals (five degrees of freedom, assuming independent paired label differences).

### 2.4 Shared-control concordance in LF1

For genes with at least 10 reads in at least three libraries and mean log-normalized expression above the lower quartile, we calculated Spearman’s ρ between the per-gene differences for each drug arm versus SEN. To account for correlation induced by subtracting the same control in both contrasts, we enumerated all 840 partitions of the nine libraries into groups of three, treating the two drug arms as interchangeable for this statistic. The upper-tail permutation probability assumes exchangeability of the libraries under the null.

### 2.5 Chromatin expression proxy and proliferation overlap

We used Roadmap ChromHMM state 9_Het in three primary skin fibroblast reference maps (E055, E056 and E057) [15]. GENCODE v38 gene coordinates were lifted to GRCh37 to match the reference maps. We classified autosomal protein-coding genes as heterochromatic when their transcription start site (TSS) fell in this state in at least two maps. Eligible genes had at least five counts in three or more untreated patient or healthy libraries. We excluded members of the two proliferation gene sets. For each target we selected three control genes on the same chromosome that lacked state 9_Het at the TSS in all three maps. Matching minimized the absolute difference in healthy reference log_2_-normalized expression plus one-quarter of the absolute difference in log_2_ genomic span. Matches could be reused across targets.

The proxy was each library’s mean target expression minus mean matched control gene expression, measured in log_2_-normalized units across the matches. Preferential repression of the target genes would produce a negative ASO minus SCR difference. We pooled the six paired label differences for this assay, calculated a descriptive 95% t interval and checked results against stricter agreement among reference maps and a gene-body definition. We also compared the observed ranges of a separately calculated proliferation signature, using symbols assigned through the lifted GENCODE annotation for this analysis. A shared range is a prerequisite for using this score to compare treated and control cultures at similar proliferation states.

### 2.6 LINE-1 RNA signal in SETDB1-knockout HAP1 cells

From the HAP1 RNA-seq series GSE203287 [16], we used six locus-level L1 tables for wild-type (GSM6165963–GSM6165965) and SETDB1-knockout cells (GSM6165966–GSM6165968). HAP1 is a leukemia-derived human cell line. The deposit describes overlaps of uniquely aligned hg38 RNA-seq reads with annotated L1 loci. We used the deposited values, which include fractions, as RNA signal because their scaling is unspecified. After verifying identical locus annotations in all six libraries, we summed values by subfamily within each library and calculated the ratio of knockout to wild-type group means. This descriptive analysis uses three biological libraries per group.

## 3. Results

### 3.1 Inflammatory scores fell alongside rising proliferation signatures

All four Hallmark inflammatory scores were lower after L1 ASO than after scrambled ASO in each of the six GEO-labeled comparisons (24 downward contrasts from six labels). The composite mean difference was −0.279 score units (descriptive 95% CI −0.333 to −0.226). Leave-one-label-out means ranged from −0.293 to −0.267. The exploratory two-sided sign-flip reference gave p = 0.03125 (2 of 64 assignments), conditional on independent, symmetric label differences.

Both syndromes showed lower interferon scores. The curated SASP mean change was −0.976 (95% CI −1.314 to −0.638) in HGPS and −0.006 (−0.255 to +0.243) in WRN, where two of three labels had a lower score (Table 1).

**Table 1.**
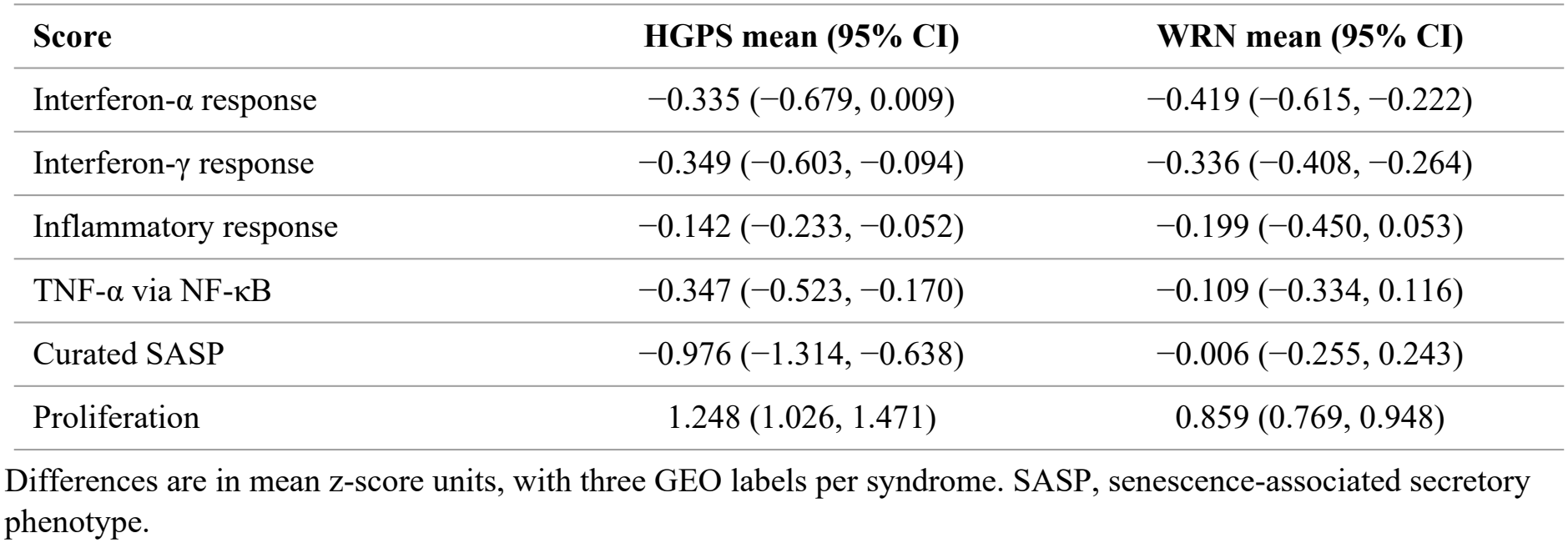
Paired ASO minus scrambled ASO differences in progeroid fibroblasts.

| **Score** | **HGPS mean (95% CI)** | **WRN mean (95% CI)** |
|---|---|---|
| Interferon-α response | −0.335 (−0.679, 0.009) | −0.419 (−0.615, −0.222) |
| Interferon-γ response | −0.349 (−0.603, −0.094) | −0.336 (−0.408, −0.264) |
| Inflammatory response | −0.142 (−0.233, −0.052) | −0.199 (−0.450, 0.053) |
| TNF-α via NF-κB | −0.347 (−0.523, −0.170) | −0.109 (−0.334, 0.116) |
| Curated SASP | −0.976 (−1.314, −0.638) | −0.006 (−0.255, 0.243) |
| Proliferation | 1.248 (1.026, 1.471) | 0.859 (0.769, 0.948) |

Differences are in mean z-score units, with three GEO labels per syndrome. SASP, senescence-associated secretory phenotype.

For all six GEO labels, the L1 ASO culture had the lowest inflammatory composite and highest proliferation-associated score across the three conditions (Fig. 1). Relative to scrambled ASO, the mean differences were −0.279 and +1.054 score units, respectively. Relative to untreated cultures, the corresponding differences were −0.298 and +1.088. Scrambled ASO versus untreated cultures gave mean differences of −0.019 and +0.035. In all three WRN comparisons, scrambled ASO increased the proliferation-associated score relative to untreated cultures (+0.057 to +0.123), and L1 ASO exceeded scrambled ASO by a further +0.829 to +0.899.

**Figure 1.**
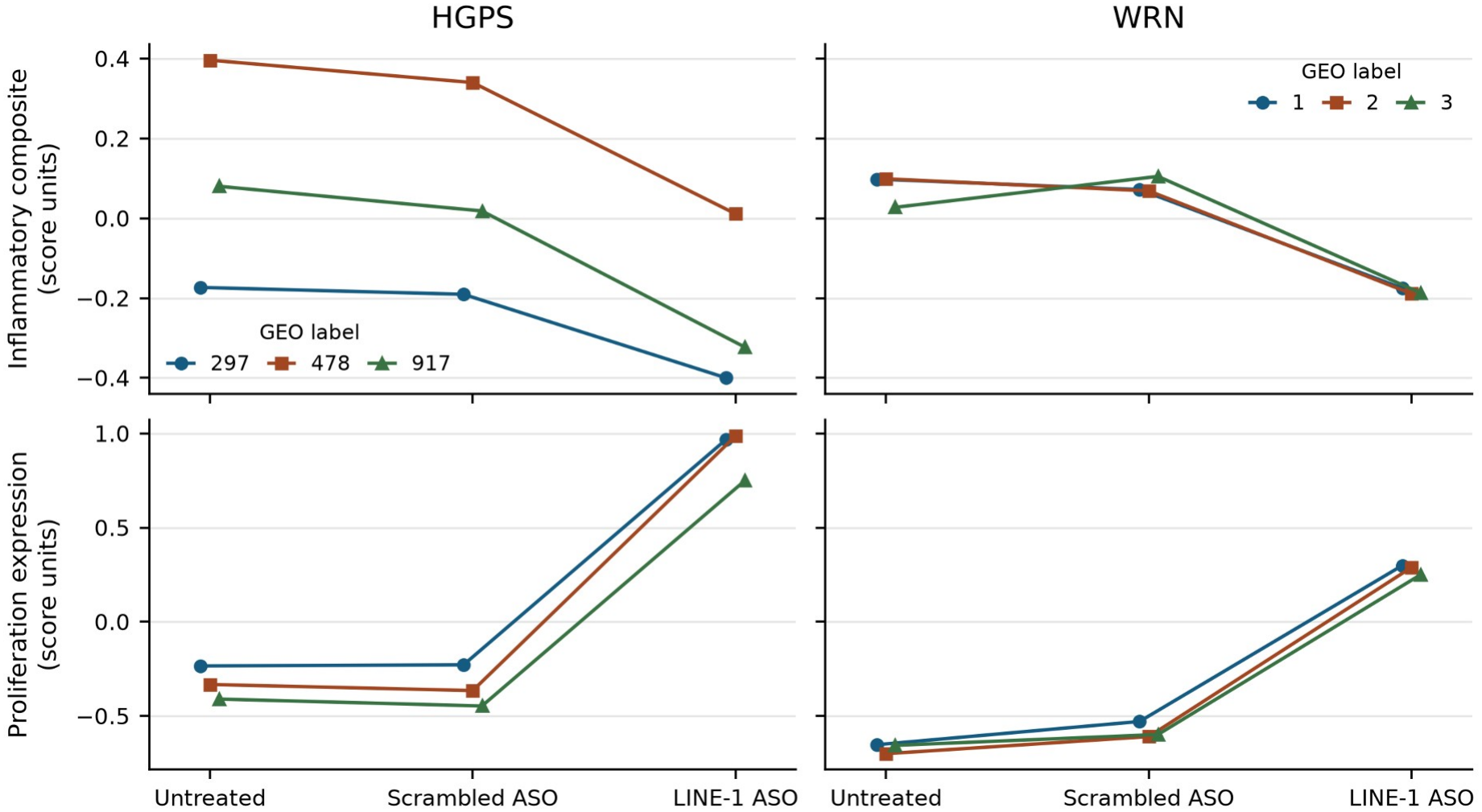
Inflammatory and proliferation-associated expression scores across three conditions in GSE198675. Each point represents one RNA-seq library. Lines connect cultures from the same GEO label across conditions. Columns show HGPS and WRN. The upper panels show the mean of four Hallmark inflammatory scores. The lower panels show the mean expression score for the union of Hallmark E2F targets and G2/M checkpoint genes.

### 3.2 Cell cycle phases and apoptosis-related expression

The Tirosh S-phase and G2/M scores increased in all six L1 ASO versus scrambled ASO comparisons (mean changes, +1.61 and +1.78 z-score units, respectively). Both Hallmark cell cycle components increased in all six comparisons. MKI67, PCNA, MCM2, TOP2A, CDK1, CCNB1, and LMNB1 expression rose in all six, while CDKN1A and CDKN2A expression fell in all six (Table 2). These directions met the exploratory criteria for a coordinated cell cycle expression response.

**Table 2.** Paired cell cycle and apoptosis-related expression differences after LINE-1 ASO.

| **Readout** | **Up / down** | **Mean difference (95% CI)** |
|---|---|---|
| S phase (Tirosh) | 6 / 0 | +1.609 (+1.287, +1.931) |
| G2/M (Tirosh) | 6 / 0 | +1.782 (+1.640, +1.924) |
| Hallmark E2F targets | 6 / 0 | +1.314 (+1.066, +1.561) |
| Hallmark G2/M checkpoint | 6 / 0 | +0.970 (+0.729, +1.211) |
| *MKI67* | 6 / 0 | +1.840 (+1.664, +2.016) |
| *CDKN1A* (p21) | 0 / 6 | −1.392 (−1.947, −0.838) |
| *CDKN2A* (p16) | 0 / 6 | −1.286 (−1.788, −0.785) |
| *LMNB1* | 6 / 0 | +1.886 (+1.755, +2.018) |
| Hallmark apoptosis | 0 / 6 | −0.154 (−0.270, −0.037) |
| Hallmark p53 pathway | 0 / 6 | −0.276 (−0.374, −0.178) |

Differences are LINE-1 ASO minus scrambled ASO across six GEO labels. Units are gene or mean gene-set z-scores. The apoptosis and p53 pathway sets exclude cell cycle panel genes. Intervals are descriptive.

**Table 3.** LF1 differences relative to the senescent control.

| **Score** | **3TC mean (95% CI)** | **AD12 label mean (95% CI)** |
|---|---|---|
| Interferon-α response | −0.226 (−0.649, 0.196) | −0.189 (−0.799, 0.421) |
| Interferon-γ response | −0.181 (−0.362, 0.00013) | −0.103 (−0.433, 0.226) |
| Inflammatory response | −0.123 (−0.358, 0.111) | −0.019 (−0.229, 0.191) |
| TNF-α via NF-κB | −0.201 (−0.490, 0.088) | 0.125 (−0.107, 0.358) |
| Curated SASP | −0.519 (−1.135, 0.098) | −0.176 (−0.329, −0.023) |
| Proliferation | 0.093 (0.014, 0.172) | 0.132 (0.035, 0.228) |

Differences are in mean z-score units, with three libraries per group from one cell line. The AD12 arm uses the deposited group label.

The filtered Hallmark apoptosis and p53 pathway scores fell in all six comparisons. Individual transcripts had mixed responses. BAX and BBC3 fell in four and five comparisons, respectively. PMAIP1 rose in all six and CASP3 rose in five. The supplementary archive gives the full paired results.

### 3.3 The chromatin expression proxy did not show preferential repression

The consensus promoter definition identified 34 target genes and 94 unique matched control genes. The relative ASO minus SCR shift was positive in all six GEO-labeled comparisons (mean +0.262, 95% CI −0.101 to +0.625 log_2_-normalized units). The target gene set fell by 0.411 units on average, while the matched set fell by 0.673 units. Agreement across all three maps and the gene-body definition yielded positive mean relative differences of +0.647 and +0.232, respectively (Fig. 2).

**Figure 2.**
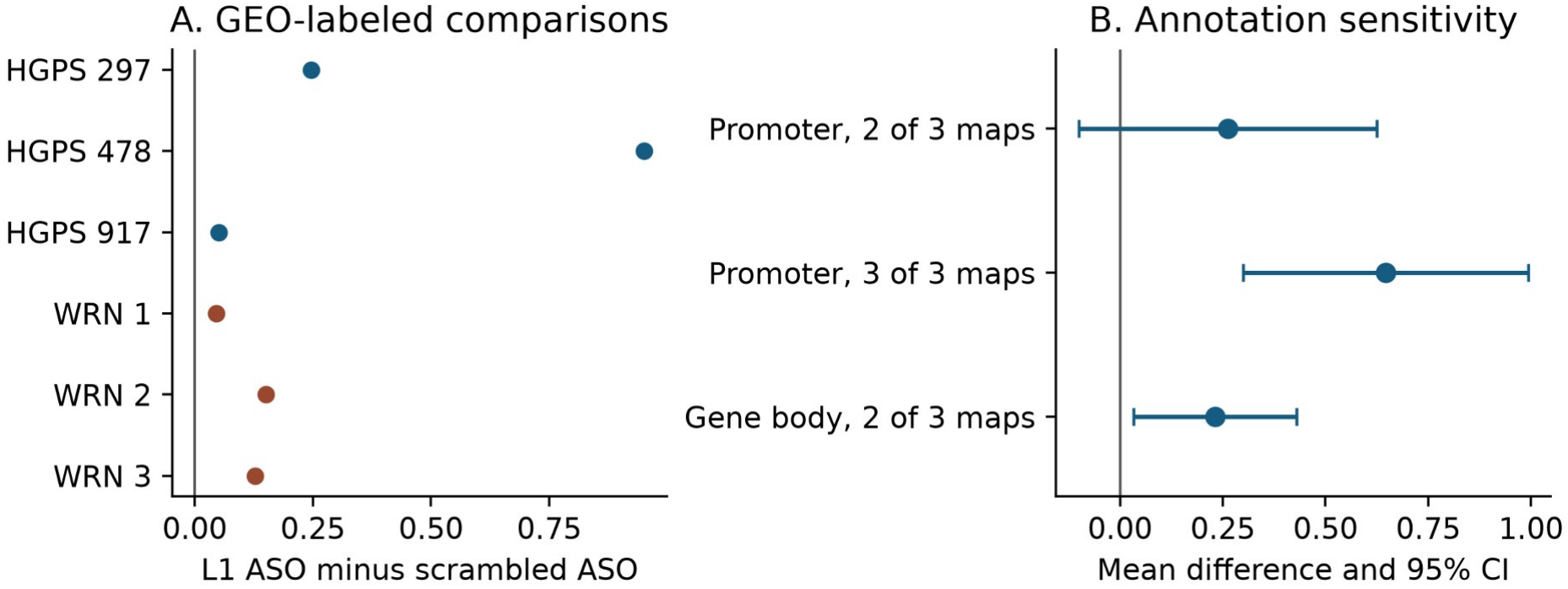
RNA proxy for silencing. A, the positive ASO minus scrambled ASO differences indicate that target genes declined less than matched genes. B, mean paired differences with descriptive 95% t intervals for three reference annotation definitions. Units are log_2_-normalized relative expression.

**Figure 3.**
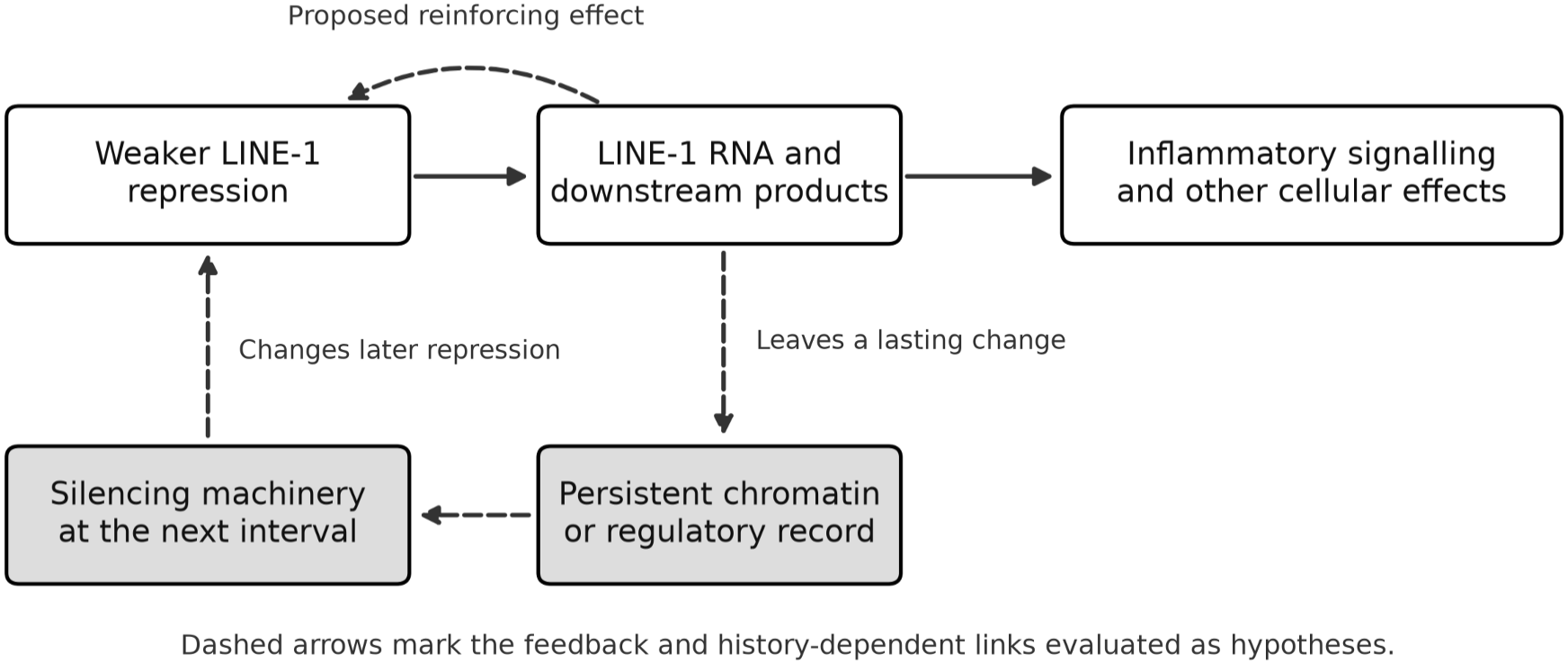
Conceptual model of L1 escape and subsequent silencing. The upper branch shows routes from weaker repression to L1 products and cellular effects. The lower branch shows the hypothesis that an encounter leaves a record that changes the machinery available to restore repression. The endpoint data do not estimate these pathways.

The reanalysis therefore provides no evidence of preferential repression of this reference-defined gene set. The assay measures ordinary gene transcripts near chromatin annotations from other donors. It does not measure H3K9me3, methylation or transcription at an L1 promoter. The two treatment groups also occupy disjoint ranges of the proliferation score at the sampled endpoint. Consequently, this dataset cannot estimate an effect on chromatin silencing at a comparable proliferation state.

### 3.4 LF1 drug responses varied by readout

All five 3TC inflammatory point estimates were below zero relative to SEN and all five descriptive intervals crossed zero. The arm labeled AD12 had a lower SASP estimate and a higher TNF-α point estimate than SEN. Its TNF-α score was higher than that in the 3TC arm (+0.326, 95% CI +0.102 to +0.551). Across 12,861 genes, observed drug concordance (ρ = 0.465) lay within the shared-control null distribution (mean 0.447, central 95% range 0.244 to 0.632, upper-tail p = 0.448).

### 3.5 Young LINE-1 subfamilies had higher RNA signal in SETDB1-knockout HAP1 cells

The six HAP1 libraries shared 6,437 annotated L1 loci across eight subfamilies. The knockout-to-wild-type ratio of mean summed RNA signal was 1.41 for L1HS and 1.51 for L1PA2. For each of these subfamilies, every knockout library was above every wild-type library. Ratios for L1PA3–L1PA8 ranged from 0.85 to 1.13 (Supplementary Data). RNA overlapping these loci can include host transcripts. The deposited values do not establish L1 promoter initiation or new insertions.

## 4. Discussion

### 4.1 The ASO response and its alternatives

The antisense response was consistently downward across the four Hallmark inflammatory scores in the six GEO-labeled comparisons. This adds a paired view to the source study, which assessed heterochromatin and senescence-associated features directly [4]. The curated SASP estimates differed between syndromes. SASP transcription, secreted protein abundance, and cell function are distinct outcomes.

The higher S-phase and G2/M scores and lower expression of cell cycle inhibitors are consistent with a larger fraction of cycling cells. The same bulk pattern could reflect altered transcription within cells, a shift in the time spent in cell cycle phases, or a change in which cells survive. Neither the phase signatures nor the apoptosis-related scores measure division or death rates. Serial live-cell counts and lineage tracking with a cell cycle readout such as EdU incorporation and a death readout such as annexin V would help distinguish division from survival effects.

An ASO response upstream of L1 products could lower inflammatory signaling within a given cell. Treatment could also change the fraction of cells in a cycling or senescent-like state. Both processes can occur together. A statistical adjustment for post-treatment proliferation cannot recover comparisons outside the observed score ranges. If the treatment itself changes proliferation, conditioning on that intermediate can also distort the total response. A single endpoint leaves open whether inflammatory signaling fell first, chromatin regulation improved first, or the observed differences mainly reflect the composition of the culture.

The original LF1 study used a distinct type I interferon gene set and found suppression in both arms [10]. Here the Hallmark and curated scores vary by readout, and the shared-control analysis provides limited evidence about whether the drugs elicit broad common responses. Compound identity in one arm, cellular target engagement, inhibitor selectivity, the shared control, and low replication govern what can be inferred. The data do not resolve the relative roles of L1 RNA, reverse transcription and endonuclease activity.

### 4.2 Covolution as a change in future genome maintenance

L1 is part of the DNA carried by the host lineage. Host chromatin and its associated machinery determine when that sequence can be expressed. Once L1 products accumulate, they can influence the cellular environment and, in some settings, a chromatin-maintaining enzyme [4]. Our application of covolution predicts that part of the effect persists through division and alters how descendants assemble the machinery that controls L1. Examples of candidate records include locus-specific histone marks or methylation that persist through a maintenance interval. Candidate machinery includes the complexes that recognize or restore those marks. A somatic insertion could be another kind of persistent record if it changes later regulation.

A transient response would follow current L1 burden. Ordinary feedback can prolong damage while L1 and host stress remain elevated. A history-dependent effect predicts different recovery after an equivalent later disturbance at comparable current L1 burden, damage and proliferative state. A slow return to baseline can also arise from residual ASO or L1 products, irreversible damage or a shift in which cells survive.

The direction of the history-dependent effect is an empirical question. Earlier L1 escape could impair later silencing or strengthen defense. A change in the initial abundance of repressed cells is distinct from a change in the rate at which tracked lineages re-establish repression. A final bulk average can conceal the loss of susceptible cells.

### 4.3 Cells can retain changes that alter later gene regulation

Fly crosses show what it takes to identify a lasting change in silencing capacity. Inherited piRNAs converted the inactive BX2 locus into a silencer that persisted after descendants lost the initiating locus [17]. In a separate cross, piRNAs spanning a junction unique to the target identified that target as a new source of guides [18]. Other fly studies linked ancestral history to defense against an active I-element [19], traced the conversion of a paternal reporter into a piRNA source after maternal small-RNA exposure [20], and showed that silencing can persist after an activating temperature shift [21].

In mouse embryonic fibroblasts, Kamada et al. [22] found that some genes responded more quickly to a second interferon-β exposure after withdrawal of the first stimulus. The enhanced response persisted for up to eight days at selected genes and was accompanied by faster RNA polymerase II recruitment and changes in chromatin marks. In human HeLa cells, Light et al. [23] found that depleting Nup98 removed the retained promoter H3K4me2 and poised RNA polymerase II and slowed gene reactivation after interferon-γ re-exposure. These studies establish memory of transcriptional activation. The corresponding LINE-1 question concerns the rebuilding of repression.

Rafanel et al. [24] traced guides against the fly element Tirant to acquired sequences in host DNA. This example identifies both a physical record and a product derived from it. The equivalent evidence in fibroblasts would be a retained state at identifiable LINE-1 loci that explains a later difference in silencing.

Our HAP1 comparison provides a human example of the direction from a host regulator to L1 RNA signal. SETDB1 status was different at sampling, and the comparison had no recovery interval. The reverse direction, from prior L1 products to the later ability of the same cells to restore repression, remains the specific prediction for the fibroblast system. The fly result also gives a reason to allow either sign. Earlier exposure could improve subsequent defense if it leaves a record that promotes silencing, or weaken it if it impairs the machinery that restores repression.

### 4.4 A minimal model and tests that distinguish feedback from memory

Let D measure a deficit in L1 repression, L the excess abundance of biologically active L1 products and R a persistent regulatory record. For equal observation intervals, a local model is

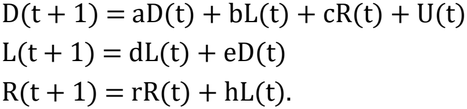

U represents other stresses. The parameters a, d, and r are retention terms between zero and one. The immediate reinforcing loop has links b and e. The retained state adds a delayed path through h and c. When current D, L, and U are matched, a difference in R predicts a difference in the next D proportional to c. The sign of ch determines whether this path tends to amplify or buffer the deficit after increased L1 products. With the delayed path absent and b and e nonnegative, the immediate loop can slow recovery even below the local instability threshold be = (1 − a)(1 − d). Here R represents persistence in the model. Evidence for a record that changes assembly requires following the retained state and the silencing complex in descendants. The endpoint data do not determine the model parameters.

#### Reciprocal feedback

Follow direct repression marks and nascent L1 transcription over time after selectively reducing L1 RNA, with cell-cycle or cell-state measurements at matched points. Preservation of repression before substantial composition changes would support a feedback contribution. Lower inflammation with an unchanged trajectory of repression would favor an effect downstream of L1 escape.

#### Persistence

Compare lineages with different prior L1 exposures when current L1 RNA and relevant products, DNA damage and cell state are comparable. Verify whether the initial perturbation has cleared. For an equivalent later disturbance, record H3K9me3 at the same L1 loci before the challenge, the immediate loss and the subsequent recovery. A primary outcome could be the time required to recover half of the initial H3K9me3 loss. Measure renewed repression of nascent L1 transcription separately. Convergence within a predefined resolution weakens the memory hypothesis for the tested interval.

#### Reconstruction

A difference in recovery after a common challenge would support history dependence under matched conditions. Test whether exchanging or erasing the candidate locus-specific pattern, while controlling its overall abundance and current cell state, changes recovery. An intact complex recruited to different loci could account for such a change. To test rebuilding, specify which functional component or connection is assembled after the record is read. Determine whether disrupting that assembly removes the recovery difference and restoring it restores the response. Compare responses across prespecified challenges with those achievable by changing the activity or occupancy of the existing complex.

#### Propagation

Horton et al. [25] found that synonymous changes redirected the mutational route by which bacteria regained motility under shared assay conditions. For LINE-1, altered silencing could change the incidence or genomic distribution of new insertions. Estimate the number of new insertions per cell division and the distribution of insertion sites in tracked lineages before differential clonal expansion substantially changes their frequencies. An effect that depends on the retained pattern and the altered assembly would connect silencing to the supply of somatically inherited variants.

### 4.5 Scope and falsification

The inference rests on three GEO labels per syndrome and one LF1 cell line. The independence of the progeroid labels is unverified. The cell cycle and apoptosis-related analyses use the same libraries as the primary comparison, and some readouts share genes or biological processes. The single healthy label cannot characterize ordinary aging. Direct molecular endpoints include active L1 transcription, activity and occupancy of silencing machinery, cytosolic L1 cDNA, and insertion junctions.

The hypothesis would be weakened if direct repression measures remain unchanged after verified L1 RNA reduction within matched cell states, or if later responses are fully explained by current burden and surviving cell composition. The lack of preferential repression in our RNA proxy narrows how the present endpoint result should be read and motivates direct measurement at L1 loci.

## 5. Conclusion

Across six GEO-labeled comparisons, all four inflammatory transcription scores fell after LINE-1 ASO, while S-phase and G2/M expression scores rose. These bulk RNA results support a shift toward cell cycle-associated expression. Actual cell division and death rates remain to be measured. The chromatin expression proxy leaves restoration of repression at LINE-1 loci unresolved. The covolution hypothesis predicts that a retained record of earlier L1 activity can change how descendants assemble silencing machinery and restore repression after a common challenge.

## Supporting information

Supplementary code and results (ZIP)

## Author contributions

Im Soobum conducted the initial analysis and drafted the original manuscript. Jong Bhak supervised the analysis and contributed the covolutionary interpretation and manuscript revision.

## Acknowledgements

We thank Francesco Della Valle and colleagues, Alexandra M. D’Ordine, Gerwald Jogl and John M. Sedivy, and Kyuheum Jeon and colleagues for making their RNA-seq datasets publicly available through the NCBI Gene Expression Omnibus.

## Data and code availability

The RNA-seq tables are available through GEO accessions GSE198675, GSE244265, and GSE203287. The accompanying archive contains scripts, software versions, source URLs and checksums, label- and library-level results, and manuscript figures. The follow-up analysis includes the phase-marker lists, gene and pathway scores, and all six label-level differences. The fly examples are drawn from the cited publications [17, 18, 19, 20, 21]. Relevant small RNA accessions include SRP012172, GSE59610, and GSE34506.

## Use of AI assistance

Claude (Anthropic) assisted with initial analysis code and manuscript development. Gemini (Google) assisted with the initial draft and review. ChatGPT and Codex (OpenAI) assisted with literature verification, drafting and editing, computational reanalysis, and figure preparation. The authors are responsible for the analysis, interpretation, and manuscript.

