## Supplementary code and results (ZIP) for "Inflammatory expression scores fall and proliferation-associated scores rise after LINE-1 antisense treatment in progeroid fibroblasts": plot_figures.py

```
"""Rebuild manuscript data figures from the tabular analysis outputs."""
import argparse
from pathlib import Path

import matplotlib
matplotlib.use("Agg")
import matplotlib.pyplot as plt
import numpy as np
import pandas as pd

COLORS = {"HGPS": "#155B82", "WRN": "#9A482F"}
SCORES = [
    ("IFN-alpha response", "IFN-α response"),
    ("IFN-gamma response", "IFN-γ response"),
    ("Inflammatory response", "Inflammatory response"),
    ("TNF-alpha via NF-kappaB", "TNF-α via NF-κB"),
    ("Curated SASP", "Curated SASP"),
    ("Proliferation", "Proliferation"),
]


def treatment_plot(count, dest):
    differences = pd.read_csv(count / "paired_aso_differences.tsv", sep="\t")
    libraries = pd.read_csv(count / "aso_scores.tsv", sep="\t").set_index("Library")
    libraries["Inflammatory composite"] = libraries[
        [name for name, _ in SCORES[:4]]
    ].mean(axis=1)
    conditions = ["NT", "SCR", "L1_ASO"]
    ticks = np.arange(len(conditions))
    labels = ["Untreated", "Scrambled ASO", "LINE-1 ASO"]
    colors = ["#155B82", "#A24722", "#397344"]
    markers = ["o", "s", "^"]
    fig, axes = plt.subplots(2, 2, figsize=(7.5, 4.15), sharex=True, sharey="row",
                             layout="constrained")
    for column, (syndrome, group) in enumerate(differences.groupby("Disease", sort=True)):
        axes[0, column].set_title(syndrome, fontsize=11)
        for idx, label in enumerate(sorted(group["Donor"])):
            pair = [f"{syndrome}_{label}_{condition}_1" for condition in conditions]
            for row, score in enumerate(["Inflammatory composite", "Proliferation"]):
                axes[row, column].plot(ticks + (idx - 1) * .035, libraries.loc[pair, score],
                                       marker=markers[idx], color=colors[idx], label=str(label),
                                       lw=1.25, ms=4)
        position = "lower left" if syndrome == "HGPS" else "upper right"
        axes[0, column].legend(title="GEO label", loc=position, ncol=3, frameon=False,
                               fontsize=7.5, title_fontsize=7.5, handlelength=1.25,
                               columnspacing=0.9)
        axes[1, column].set_xticks(ticks, labels, fontsize=8)
    for axis in axes.flat:
        axis.spines[["top", "right"]].set_visible(False)
        axis.set_axisbelow(True)
        axis.grid(axis="y", color="#E6E6E6", linewidth=.75)
        axis.set_xlim(-.23, 2.23)
        axis.tick_params(axis="y", labelsize=8)
    axes[0, 0].set_ylabel("Inflammatory composite\n(score units)", fontsize=9)
    axes[1, 0].set_ylabel("Proliferation expression\n(score units)", fontsize=9)
    fig.savefig(dest / "Figure_1.png", dpi=330)
    plt.close(fig)


def feedback_plot(feedback, dest):
    donors = pd.read_csv(feedback / "donor_scores.tsv", sep="\t")
    main = donors.loc[donors.analysis.eq("TSS consensus (2 of 3)")]
    effects = pd.read_csv(feedback / "effects.tsv", sep="\t")
    selection = effects.loc[effects.disease.eq("All") & effects.comparison.eq("ASO_minus_SCR")]
    contrasts = [
        ("TSS consensus (2 of 3)", "Promoter, 2 of 3 maps"),
        ("TSS strict (3 of 3)", "Promoter, 3 of 3 maps"),
        ("Gene body consensus", "Gene body, 2 of 3 maps"),
    ]
    fig, axs = plt.subplots(1, 2, figsize=(7.5, 2.85), layout="constrained")
    for axis in axs:
        axis.axvline(0, color="#555555", lw=0.9)
        axis.spines[["top", "right"]].set_visible(False)
    for i, row in enumerate(main.itertuples(index=False)):
        axs[0].scatter(row.ASO_minus_SCR, i, color=COLORS[row.disease], s=25)
    axs[0].set(yticks=range(len(main)),
               yticklabels=[f"{row.disease} {row.line}" for row in main.itertuples(index=False)],
               xlabel="L1 ASO minus scrambled ASO", title="A. GEO-labeled comparisons")
    axs[0].invert_yaxis()

    for i, (key, _) in enumerate(contrasts):
        row = selection.loc[selection.analysis == key].iloc[0]
        axs[1].errorbar(row["mean"], i, fmt="o", color="#155B82", capsize=3,
                        xerr=[[row["mean"] - row.ci_low], [row.ci_high - row["mean"]]])
    axs[1].set(yticks=range(len(contrasts)), yticklabels=[item[1] for item in contrasts],
               xlabel="Mean difference and 95% CI", title="B. Annotation sensitivity",
               ylim=[len(contrasts)-0.45, -0.55])
    fig.savefig(dest / "Figure_2.png", dpi=330)
    plt.close(fig)


def main():
    parser = argparse.ArgumentParser(description=__doc__)
    parser.add_argument("--count", type=Path, required=True)
    parser.add_argument("--feedback", type=Path, required=True)
    parser.add_argument("--output", type=Path, required=True)
    args = parser.parse_args()
    args.output.mkdir(parents=True, exist_ok=True)
    treatment_plot(args.count, args.output)
    feedback_plot(args.feedback, args.output)


if __name__ == "__main__":
    main()
```
