## Supplementary code and results (ZIP) for "Inflammatory expression scores fall and proliferation-associated scores rise after LINE-1 antisense treatment in progeroid fibroblasts": README.md

# Supplementary analyses and figures

Inflammatory expression scores fall and proliferation-associated scores rise after LINE-1 antisense treatment in progeroid fibroblasts

Im Soobum and Jong Bhak

## Unit of analysis

The six GSE198675 comparisons pair ASO and scrambled ASO by syndrome and deposited sample label. The number of independent patients is unverified. Donor fields, filenames, and legacy plot labels denote GEO identifiers. Paired t intervals assume independent label differences; the sign-flip reference also assumes symmetry. These calculations do not establish patient-level replication.

## Reproduce the results

Run from the extracted folder with Python 3.11 or later.

```sh
python -m pip install -r requirements.txt
python reanalyse_geo_counts.py --inputs inputs --output results/count --download
python test_line1_feedback.py --inputs inputs --output results/feedback --download
python summarise_hap1_line1.py --archive inputs/GSE203287_RAW.tar --output results/hap1 --download
python score_cell_cycle.py --inputs inputs --output results/cell_cycle --download
python plot_figures.py --count results/count --feedback results/feedback --output figures
```

The first two scripts download the public NCBI GEO count tables and GRCh38/GRCh37 annotation files, the MSigDB v2024.1.Hs Hallmark sets and the Roadmap fibroblast ChromHMM tracks. Each script writes the input URLs and SHA-256 values to its own `inputs.tsv`. To run offline, retrieve those inputs separately using the recorded names and omit `--download`. The two scripts share the ASO count file and Hallmark gene sets.

## Files

- `results/count/score_effects.tsv` contains the signature effects and descriptive confidence intervals shown in Tables 1 and 3 and the direct LF1 inhibitor contrast.
- `results/count/paired_aso_differences.tsv`, `aso_scores.tsv` and `drug_scores.tsv` contain GEO-label and library scores. `drug_concordance.tsv` contains the exact shared-control permutation result.
- `results/count/aso_inflammatory_summary.tsv` reports the post hoc equal-weight composite of the four Hallmark inflammation contrasts across six GEO labels. It includes the descriptive t interval, leave-one-label-out range and the two-sided exact sign-flip calculation over the 64 label-level assignments.
- `results/feedback/effects.tsv` contains the chromatin proxy estimates across reference definitions. In that folder, `matched_gene_sets.tsv` lists each target and control pair, `donor_scores.tsv` records paired effects and `component_scores.tsv` decomposes those effects into target and control expression. `proliferation_overlap.tsv` and `proliferation_scores.tsv` record the overlap assessment.
- `results/hap1/subfamily_summary.tsv` reports locus totals, group means and knockout-to-wild-type ratios for all eight annotated subfamilies. The accompanying `library_signal.tsv` gives the six individual library summaries, and `inputs.tsv` records the original GEO archive and SHA-256 checksum. Omit `--download` for an offline run with the archive already present.
- `results/cell_cycle/` contains the summary underlying Table 2, all 20 readouts for each of the six paired GEO labels, all 21 library scores, and source checksums. `tirosh_seurat_cc_genes.txt` is the text export of Seurat's original `cc.genes` lists (43 S-phase entries followed by 54 G2/M entries). The scoring script maps MLF1IP, FAM64A, and HN1 to CENPU, PIMREG, and JPT1 in the GENCODE v38 counts. The Hallmark apoptosis and p53 scores exclude all genes in the four cell cycle panels. This Python implementation reconstructs the follow-up described in the Korean report, using the same count preprocessing as the main manuscript. It reproduces the qualitative findings. A few rounded values differ slightly from the original report. The manuscript and this archive use the recalculated values.
- `figures/` contains the three manuscript figures. The plotting script regenerates Figures 1 and 2. Figure 3 is the conceptual artwork carried forward from the journal draft. The earlier supplementary plot in `results/feedback/donor_results.png` shows the overlap check and main chromatin contrast side by side.

In GSE244265, AD12 is the group label used by the original article and deposited count table. The treatment-characteristic field of the three corresponding GEO sample records identifies the distinct compound AD18. Compound-specific interpretations remain provisional.

The fibroblast analyses start from deposited gene counts in [GSE198675](https://www.ncbi.nlm.nih.gov/geo/query/acc.cgi?acc=GSE198675) and [GSE244265](https://www.ncbi.nlm.nih.gov/geo/query/acc.cgi?acc=GSE244265). The HAP1 analysis uses the deposited locus-level L1 RNA signal in [GSE203287](https://www.ncbi.nlm.nih.gov/geo/query/acc.cgi?acc=GSE203287). Its values include fractions and their scaling is unspecified. The GEO series links PMID 37494662, which describes an unrelated mouse spleen study. The manuscript cites the dataset directly.

The Drosophila measurements are taken from the cited publications. [De Vanssay et al.](https://doi.org/10.1038/nature11416) report the trans-silencing percentages, [Le Thomas et al.](https://doi.org/10.1101/gad.245514.114) trace target-derived guides, [Grentzinger et al.](https://doi.org/10.1101/gr.136614.111) report the I-element challenge, and [Luo et al.](https://doi.org/10.1016/j.molcel.2023.09.033) and [Casier et al.](https://doi.org/10.7554/eLife.39842) examine guide production after prior RNA or temperature exposure. The scripts reproduce the human reanalyses.
