## Supplementary code and results (ZIP) for "Inflammatory expression scores fall and proliferation-associated scores rise after LINE-1 antisense treatment in progeroid fibroblasts": reanalyse_geo_counts.py

```
"""Sensitivity analysis of LINE-1 fibroblast RNA-seq using GEO count tables.

Requires Python 3.11 or later, NumPy 2.3.5, pandas 2.2.3 and SciPy 1.17.0.
Run: python reanalyse_geo_counts.py --inputs inputs --output results
With --download the script retrieves missing inputs from their source archives.
The script analyses deposited gene counts. It does not rerun alignment,
DESeq2, TE quantification, or the simulation in the main analysis.
"""

import argparse
import gzip
import hashlib
from itertools import combinations, product
from pathlib import Path
import re
from urllib.request import urlretrieve

import numpy as np
import pandas as pd
from scipy.stats import rankdata, t

SOURCES = {
    "aso_counts.tsv.gz": (
        "https://ftp.ncbi.nlm.nih.gov/geo/series/GSE198nnn/GSE198675/suppl/"
        "GSE198675_rawcounts.txt.gz"
    ),
    "drug_counts.tsv.gz": (
        "https://ftp.ncbi.nlm.nih.gov/geo/series/GSE244nnn/GSE244265/suppl/"
        "GSE244265_SEN_3TC_AD12_rawcounts.txt.gz"
    ),
    "gencode.v38.annotation.gtf.gz": (
        "https://ftp.ebi.ac.uk/pub/databases/gencode/Gencode_human/"
        "release_38/gencode.v38.annotation.gtf.gz"
    ),
    "hallmark.gmt": (
        "https://data.broadinstitute.org/gsea-msigdb/msigdb/release/"
        "2024.1.Hs/h.all.v2024.1.Hs.symbols.gmt"
    ),
}
HALLMARK_SCORES = {
    "IFN-alpha response": "HALLMARK_INTERFERON_ALPHA_RESPONSE",
    "IFN-gamma response": "HALLMARK_INTERFERON_GAMMA_RESPONSE",
    "Inflammatory response": "HALLMARK_INFLAMMATORY_RESPONSE",
    "TNF-alpha via NF-kappaB": "HALLMARK_TNFA_SIGNALING_VIA_NFKB",
}
SASP = """
IL6 IL1A IL1B CXCL8 CXCL1 CXCL2 CXCL3 CCL2 CCL7 CCL20 CSF2 CSF3 MMP1 MMP3
MMP10 SERPINE1 IGFBP3 IGFBP7 GDF15 ICAM1 LIF
""".split()
GENE_ID_VERSION = re.compile(r"\.\d+(?=_PAR_Y$|$)")
ASO_PATTERN = re.compile(r"(HGPS|WRN)_(\d+)_(L1_ASO|SCR|NT)_1")


def symbol_map(gtf_path):
    mapping = {}
    with gzip.open(gtf_path, "rt") as handle:
        for line in handle:
            if line.startswith("#"):
                continue
            fields = line.rstrip("\n").split("\t")
            if fields[2] == "gene":
                gene_id = re.search(r'gene_id "([^"]+)"', fields[8])[1]
                symbol = re.search(r'gene_name "([^"]+)"', fields[8])[1]
                mapping[GENE_ID_VERSION.sub("", gene_id)] = symbol
    return mapping


def read_counts(path):
    data = pd.read_csv(path, sep="\t", comment="#", index_col="Geneid")
    return data.drop(columns=["Chr", "Start", "End", "Strand", "Length"])


def log_normalised_counts(counts):
    # Use genes with positive counts in every library to estimate size factors.
    positive = counts.loc[(counts > 0).all(axis=1)]
    log_counts = np.log(positive)
    ratios = np.exp(log_counts.sub(log_counts.mean(axis=1), axis=0))
    size_factors = ratios.median(axis=0)
    size_factors /= np.exp(np.log(size_factors).mean())
    return np.log2(counts.div(size_factors, axis=1) + 1)


def gene_set_scores(log_counts, sets):
    standard_deviation = log_counts.std(axis=1, ddof=1)
    eligible = log_counts.loc[standard_deviation > 0]
    z = eligible.sub(eligible.mean(axis=1), axis=0).div(
        standard_deviation.loc[eligible.index], axis=0
    )
    scores = {}
    coverage = {}
    for name, genes in sets.items():
        members = z.index.intersection(genes)
        scores[name] = z.loc[members].mean(axis=0)
        coverage[name] = len(members)
    return pd.DataFrame(scores), coverage


def intervals(difference, standard_error, degrees_of_freedom):
    margin = t.ppf(0.975, degrees_of_freedom) * standard_error
    return difference, difference - margin, difference + margin


def inflammatory_summary(paired):
    """Give each donor equal weight and preserve within-donor pathway dependence."""
    composite = paired[list(HALLMARK_SCORES)].mean(axis=1)
    observed, lower, upper = intervals(composite.mean(), composite.sem(), len(composite) - 1)
    signs = np.asarray(list(product((-1, 1), repeat=len(composite))))
    null = (signs * composite.to_numpy()).mean(axis=1)
    extreme = (np.abs(null) >= abs(observed) - 1e-12).sum()
    leave_one_out = (composite.sum() - composite) / (len(composite) - 1)
    return pd.DataFrame([{
        "donors": len(composite),
        "donors_lower": (composite < 0).sum(),
        "mean_paired_difference": observed,
        "ci_lower": lower,
        "ci_upper": upper,
        "leave_one_out_min": leave_one_out.min(),
        "leave_one_out_max": leave_one_out.max(),
        "sign_flip_partitions": len(null),
        "sign_flip_extreme": extreme,
        "sign_flip_two_sided_p": extreme / len(null),
    }])


def drug_estimates(scores, treatment, reference):
    treated = scores.loc[scores.index.str.startswith(treatment + "_")]
    control = scores.loc[scores.index.str.startswith(reference + "_")]
    degrees_of_freedom = len(treated) + len(control) - 2
    pooled_variance = (
        (len(treated) - 1) * treated.var() + (len(control) - 1) * control.var()
    ) / degrees_of_freedom
    standard_error = np.sqrt(pooled_variance * (1 / len(treated) + 1 / len(control)))
    return intervals(treated.mean() - control.mean(), standard_error, degrees_of_freedom)


def exact_concordance(drug_log_counts, drug_counts):
    eligible = drug_log_counts.loc[(drug_counts >= 10).sum(axis=1) >= 3]
    mean_expression = eligible.mean(axis=1)
    x = eligible.loc[mean_expression > mean_expression.quantile(0.25)].to_numpy()
    means = {group: x[:, group].mean(axis=1) for group in combinations(range(9), 3)}

    def correlation(control, arm_a, arm_b):
        ranks_a = rankdata(means[arm_a] - means[control])
        ranks_b = rankdata(means[arm_b] - means[control])
        return np.corrcoef(ranks_a, ranks_b)[0, 1]

    assert list(drug_counts.columns) == [
        f"{group}_{replicate}"
        for group in ("SEN", "3TC", "AD12")
        for replicate in range(1, 4)
    ]
    observed = correlation((0, 1, 2), (3, 4, 5), (6, 7, 8))
    all_columns = set(range(9))
    null = []
    for control in means:
        remaining = sorted(all_columns.difference(control))
        # Swapping the two drug groups leaves Spearman's rho unchanged.
        for other_columns in combinations(remaining[1:], 2):
            arm_a = (remaining[0], *other_columns)
            arm_b = tuple(sorted(set(remaining).difference(arm_a)))
            null.append(correlation(control, arm_a, arm_b))
    assert len(null) == 840
    null = np.asarray(null)
    return pd.DataFrame(
        [{
            "genes": x.shape[0],
            "unique_partitions": len(null),
            "rho": observed,
            "null_mean": null.mean(),
            "null_2.5_percentile": np.quantile(null, 0.025),
            "null_97.5_percentile": np.quantile(null, 0.975),
            "upper_tail_p": (null >= observed - 1e-12).mean(),
        }]
    )


def main():
    parser = argparse.ArgumentParser(description=__doc__)
    parser.add_argument("--inputs", type=Path, required=True)
    parser.add_argument("--output", type=Path, required=True)
    parser.add_argument("--download", action="store_true")
    args = parser.parse_args()
    args.inputs.mkdir(parents=True, exist_ok=True)
    args.output.mkdir(parents=True, exist_ok=True)
    hashes = []
    for name, url in SOURCES.items():
        path = args.inputs / name
        if not path.exists():
            if not args.download:
                parser.error(f"Input missing: {path}. Use --download or retrieve {url}.")
            temporary_path = path.with_name(path.name + ".part")
            urlretrieve(url, temporary_path)
            temporary_path.replace(path)
        with path.open("rb") as handle:
            checksum = hashlib.file_digest(handle, "sha256").hexdigest()
        hashes.append({"filename": name, "sha256": checksum, "url": url})
    pd.DataFrame(hashes).to_csv(args.output / "inputs.tsv", sep="\t", index=False)

    hallmark_sets = {}
    for line in (args.inputs / "hallmark.gmt").read_text().splitlines():
        name, _, *genes = line.split("\t")
        hallmark_sets[name] = set(genes)
    sets = {label: hallmark_sets[name] for label, name in HALLMARK_SCORES.items()}
    sets["Curated SASP"] = set(SASP)
    sets["Proliferation"] = (
        hallmark_sets["HALLMARK_E2F_TARGETS"] | hallmark_sets["HALLMARK_G2M_CHECKPOINT"]
    )

    aso = read_counts(args.inputs / "aso_counts.tsv.gz")
    aso.index = aso.index.map(symbol_map(args.inputs / "gencode.v38.annotation.gtf.gz"))
    aso = aso.loc[aso.index.notna()].groupby(level=0).sum()
    drug = read_counts(args.inputs / "drug_counts.tsv.gz").groupby(level=0).sum()
    aso_log = log_normalised_counts(aso)
    drug_log = log_normalised_counts(drug)
    aso_scores, aso_coverage = gene_set_scores(aso_log, sets)
    drug_scores, drug_coverage = gene_set_scores(drug_log, sets)

    paired_scores = []
    for library in aso_scores.index:
        parsed = ASO_PATTERN.fullmatch(library)
        if parsed and parsed[3] == "L1_ASO":
            comparator = f"{parsed[1]}_{parsed[2]}_SCR_1"
            paired_scores.append(
                (aso_scores.loc[library] - aso_scores.loc[comparator]).rename(
                    (parsed[1], parsed[2])
                )
            )
    paired = pd.DataFrame(paired_scores).rename_axis(["Disease", "Donor"])
    rows = []
    for disease, group in paired.groupby(level="Disease"):
        mean, lo, hi = intervals(group.mean(), group.sem(), len(group) - 1)
        for name in sets:
            rows.append(
                [disease, "L1 ASO - SCR", name, aso_coverage[name], mean[name],
                 lo[name], hi[name], int((group[name] < 0).sum())]
            )
    for treatment, control in [("3TC", "SEN"), ("AD12", "SEN"), ("AD12", "3TC")]:
        mean, lo, hi = drug_estimates(drug_scores, treatment, control)
        for name in sets:
            rows.append(
                ["LF1", f"{treatment} - {control}", name, drug_coverage[name],
                 mean[name], lo[name], hi[name], ""]
            )
    pd.DataFrame(
        rows,
        columns=["Group", "Contrast", "Score", "Genes", "Mean difference",
                 "95% CI lower", "95% CI upper", "Donors with lower score"],
    ).to_csv(args.output / "score_effects.tsv", sep="\t", index=False, float_format="%.8f")
    aso_scores.to_csv(args.output / "aso_scores.tsv", sep="\t", index_label="Library")
    drug_scores.to_csv(args.output / "drug_scores.tsv", sep="\t", index_label="Library")
    paired.to_csv(args.output / "paired_aso_differences.tsv", sep="\t")
    inflammatory_summary(paired).to_csv(
        args.output / "aso_inflammatory_summary.tsv", sep="\t", index=False, float_format="%.8f"
    )
    exact_concordance(drug_log, drug).to_csv(
        args.output / "drug_concordance.tsv", sep="\t", index=False, float_format="%.8f"
    )


if __name__ == "__main__":
    main()
```
