## Supplementary code and results (ZIP) for "Inflammatory expression scores fall and proliferation-associated scores rise after LINE-1 antisense treatment in progeroid fibroblasts": score_cell_cycle.py

```
"""Reproduce the paired GSE198675 cell-cycle and apoptosis expression analysis."""
import argparse
import hashlib
from pathlib import Path
from urllib.request import urlretrieve

import pandas as pd

from reanalyse_geo_counts import (
    ASO_PATTERN, SOURCES, gene_set_scores, intervals, log_normalised_counts,
    read_counts, symbol_map,
)

SOURCE_NAMES = ["aso_counts.tsv.gz", "gencode.v38.annotation.gtf.gz", "hallmark.gmt"]
PHASE_ALIASES = {"MLF1IP": "CENPU", "FAM64A": "PIMREG", "HN1": "JPT1"}
SEURAT_DATA = "https://raw.githubusercontent.com/satijalab/seurat/main/data/cc.genes.rda"
MARKERS = ("MKI67 PCNA MCM2 TOP2A CDK1 CCNB1 CDKN1A CDKN2A LMNB1 "
           "BAX BBC3 PMAIP1 CASP3 BCL2").split()


def signature_sets(inputs, phase_file):
    hallmark = {}
    for line in (inputs / "hallmark.gmt").read_text(encoding="utf8").splitlines():
        name, _, *genes = line.split("\t")
        hallmark[name] = set(genes)
    phase = phase_file.read_text(encoding="utf8").split()
    if len(phase) != 97:
        raise ValueError("The Seurat reference must contain 43 S and 54 G2/M markers.")
    phase = [PHASE_ALIASES.get(gene, gene) for gene in phase]
    sets = {
        "S phase (Tirosh)": set(phase[:43]),
        "G2/M (Tirosh)": set(phase[43:]),
        "Hallmark E2F targets": hallmark["HALLMARK_E2F_TARGETS"],
        "Hallmark G2/M checkpoint": hallmark["HALLMARK_G2M_CHECKPOINT"],
    }
    cycling = set().union(*sets.values())
    for name, key in [("Hallmark apoptosis", "HALLMARK_APOPTOSIS"),
                      ("Hallmark p53 pathway", "HALLMARK_P53_PATHWAY")]:
        sets[name] = hallmark[key] - cycling
    return sets | {gene: {gene} for gene in MARKERS}


def paired_differences(scores):
    rows = {}
    for library in scores.index:
        parsed = ASO_PATTERN.fullmatch(library)
        if parsed and parsed[3] == "L1_ASO":
            syndrome, identifier, _ = parsed.groups()
            rows[syndrome, int(identifier)] = (
                scores.loc[library] - scores.loc[f"{syndrome}_{identifier}_SCR_1"]
            )
    paired = pd.DataFrame.from_dict(rows, orient="index").sort_index()
    return paired.rename_axis(["Syndrome", "GEO label"])


def main():
    parser = argparse.ArgumentParser(description=__doc__)
    parser.add_argument("--inputs", type=Path, required=True)
    parser.add_argument("--output", type=Path, required=True)
    parser.add_argument("--download", action="store_true")
    args = parser.parse_args()
    args.inputs.mkdir(parents=True, exist_ok=True)
    args.output.mkdir(parents=True, exist_ok=True)
    phase_file = Path(__file__).resolve().with_name("tirosh_seurat_cc_genes.txt")
    provenance = []
    for name in SOURCE_NAMES:
        path = args.inputs / name
        if not path.exists():
            if not args.download:
                parser.error(f"Input missing: {path}. Use --download to retrieve it.")
            partial = path.with_suffix(path.suffix + ".part")
            urlretrieve(SOURCES[name], partial)
            partial.replace(path)
        with path.open("rb") as handle:
            provenance.append((name, hashlib.file_digest(handle, "sha256").hexdigest(),
                               SOURCES[name]))
    provenance.append((phase_file.name, hashlib.sha256(phase_file.read_bytes()).hexdigest(),
                       SEURAT_DATA))
    pd.DataFrame(provenance, columns=["filename", "sha256", "source_url"]).to_csv(
        args.output / "inputs.tsv", sep="\t", index=False
    )

    counts = read_counts(args.inputs / "aso_counts.tsv.gz")
    if counts.shape[1] != 21:
        raise ValueError("Expected 21 GSE198675 libraries.")
    counts.index = counts.index.map(symbol_map(args.inputs / "gencode.v38.annotation.gtf.gz"))
    counts = counts.loc[counts.index.notna()].groupby(level=0).sum()
    sets = signature_sets(args.inputs, phase_file)
    scores, coverage = gene_set_scores(log_normalised_counts(counts), sets)
    paired = paired_differences(scores)
    if list(paired.index) != [("HGPS", 297), ("HGPS", 478), ("HGPS", 917),
                              ("WRN", 1), ("WRN", 2), ("WRN", 3)]:
        raise ValueError("Expected the six specified GSE198675 pairs.")
    if paired.isna().any().any():
        raise ValueError("At least one readout has no eligible genes.")
    mean, low, high = intervals(paired.mean(), paired.sem(), len(paired) - 1)
    summary = pd.DataFrame({
        "Panel genes": {name: len(genes) for name, genes in sets.items()},
        "Scored genes": coverage,
        "Increased": paired.gt(0).sum(),
        "Decreased": paired.lt(0).sum(),
        "Mean difference": mean,
        "95% CI lower": low,
        "95% CI upper": high,
        "HGPS mean": paired.loc["HGPS"].mean(),
        "WRN mean": paired.loc["WRN"].mean(),
    }).reindex(sets)
    summary.to_csv(args.output / "summary.tsv", sep="\t", index_label="Readout",
                   float_format="%.8f")
    paired.to_csv(args.output / "paired_differences.tsv", sep="\t", float_format="%.8f")
    scores.to_csv(args.output / "library_scores.tsv", sep="\t", index_label="Library",
                  float_format="%.8f")


if __name__ == "__main__":
    main()
```
