## Supplementary code and results (ZIP) for "Inflammatory expression scores fall and proliferation-associated scores rise after LINE-1 antisense treatment in progeroid fibroblasts": summarise_hap1_line1.py

```
"""Summarise the deposited locus-level LINE-1 RNA signal for six HAP1 libraries."""

import argparse
import csv
import gzip
import hashlib
import io
import tarfile
from collections import Counter, defaultdict
from math import fsum, isfinite
from pathlib import Path
from statistics import mean
from urllib.request import urlretrieve


URL = "https://ftp.ncbi.nlm.nih.gov/geo/series/GSE203nnn/GSE203287/suppl/GSE203287_RAW.tar"
SAMPLES = {
    "GSM6165963": ("WT", "GSM6165963_HAP1_WT_Rseq_1.L1.count.txt.gz"),
    "GSM6165964": ("WT", "GSM6165964_HAP1_WT_Rseq_2.L1.count.txt.gz"),
    "GSM6165965": ("WT", "GSM6165965_HAP1_WT_Rseq_3.L1.count.txt.gz"),
    "GSM6165966": ("SETDB1 KO", "GSM6165966_HAP1_KO_Rseq_1.L1.count.txt.gz"),
    "GSM6165967": ("SETDB1 KO", "GSM6165967_HAP1_KO_Rseq_2.L1.count.txt.gz"),
    "GSM6165968": ("SETDB1 KO", "GSM6165968_HAP1_KO_Rseq_3.L1.count.txt.gz"),
}
SUBFAMILIES = ("L1HS", "L1PA2", "L1PA3", "L1PA4", "L1PA5", "L1PA6", "L1PA7", "L1PA8")


def read_signal(archive, filename):
    loci = {}
    signal = defaultdict(list)
    with archive.extractfile(filename) as compressed:
        with io.TextIOWrapper(gzip.GzipFile(fileobj=compressed), encoding="utf-8") as table:
            rows = csv.reader(table, delimiter="\t")
            _, annotation, _ = next(rows)
            if annotation != "L1sub":
                raise ValueError(f"Unexpected subfamily column in {filename}")
            for locus, subfamily, value_text in rows:
                value = float(value_text)
                if locus in loci or subfamily not in SUBFAMILIES or not isfinite(value) or value < 0:
                    raise ValueError(f"Invalid or duplicate annotation/signal for {locus} in {filename}")
                loci[locus] = subfamily
                signal[subfamily].append(value)
    return loci, {subfamily: fsum(values) for subfamily, values in signal.items()}


def write_tsv(path, header, rows):
    with path.open("w", newline="", encoding="utf-8") as handle:
        writer = csv.writer(handle, delimiter="\t", lineterminator="\n")
        writer.writerow(header)
        writer.writerows(rows)


def main():
    parser = argparse.ArgumentParser(description=__doc__)
    parser.add_argument("--archive", type=Path, required=True)
    parser.add_argument("--output", type=Path, required=True)
    parser.add_argument("--download", action="store_true", help="Download the official GEO archive if absent.")
    args = parser.parse_args()

    if args.download and not args.archive.is_file():
        args.archive.parent.mkdir(parents=True, exist_ok=True)
        staged = args.archive.with_suffix(".download")
        urlretrieve(URL, staged)
        staged.replace(args.archive)

    reference_loci = None
    sample_rows = []
    group_signal = defaultdict(list)
    with tarfile.open(args.archive, mode="r:*") as archive:
        for accession, (group, filename) in SAMPLES.items():
            loci, signal = read_signal(archive, filename)
            if reference_loci is None:
                reference_loci = loci
            if loci != reference_loci:
                raise ValueError(f"LINE-1 locus annotations differ for {accession}")
            for subfamily in SUBFAMILIES:
                total = signal[subfamily]
                sample_rows.append((accession, group, subfamily, f"{total:.9f}"))
                group_signal[group, subfamily].append(total)

    num_loci = Counter(reference_loci.values())
    summary_rows = []
    for subfamily in SUBFAMILIES:
        wt = group_signal["WT", subfamily]
        ko = group_signal["SETDB1 KO", subfamily]
        wt_mean, ko_mean = mean(wt), mean(ko)
        summary_rows.append((
            subfamily, num_loci[subfamily], len(wt), len(ko),
            f"{wt_mean:.9f}", f"{ko_mean:.9f}", f"{ko_mean / wt_mean:.9f}",
            str(min(ko) > max(wt)).lower(),
        ))

    args.output.mkdir(parents=True, exist_ok=True)
    write_tsv(args.output / "library_signal.tsv", ("accession", "group", "subfamily", "summed_signal"), sample_rows)
    write_tsv(
        args.output / "subfamily_summary.tsv",
        ("subfamily", "loci", "wt_n", "ko_n", "wt_mean", "ko_mean", "ko_to_wt", "all_ko_above_all_wt"),
        summary_rows,
    )
    with args.archive.open("rb") as handle:
        digest = hashlib.file_digest(handle, "sha256").hexdigest()
    write_tsv(args.output / "inputs.tsv", ("accession", "url", "sha256"), [("GSE203287", URL, digest)])


if __name__ == "__main__":
    main()
```
