## Supplementary code and results (ZIP) for "Inflammatory expression scores fall and proliferation-associated scores rise after LINE-1 antisense treatment in progeroid fibroblasts": test_line1_feedback.py

```
"""Exploratory LINE-1 ASO endpoint analysis using GSE198675 and Roadmap.

Python 3.11+ with numpy, pandas, scipy and matplotlib. For example:
    python test_line1_feedback.py --inputs inputs --output results --download
"""
import argparse
import gzip
import hashlib
from itertools import product
from pathlib import Path
import re
from urllib.request import urlretrieve

import matplotlib
matplotlib.use("Agg")
import matplotlib.pyplot as plt
import numpy as np
import pandas as pd
from scipy.stats import t

ROADMAP = (
    "https://egg2.wustl.edu/roadmap/data/byFileType/chromhmmSegmentations/"
    "ChmmModels/coreMarks/jointModel/final"
)
ATLAS_IDS = ("E055", "E056", "E057")
SOURCES = {
    "aso_counts.tsv.gz": (
        "https://ftp.ncbi.nlm.nih.gov/geo/series/GSE198nnn/GSE198675/suppl/"
        "GSE198675_rawcounts.txt.gz"
    ),
    "gencode.v38lift37.gtf.gz": (
        "https://ftp.ebi.ac.uk/pub/databases/gencode/Gencode_human/release_38/"
        "GRCh37_mapping/gencode.v38lift37.annotation.gtf.gz"
    ),
    "hallmark.gmt": (
        "https://data.broadinstitute.org/gsea-msigdb/msigdb/release/2024.1.Hs/"
        "h.all.v2024.1.Hs.symbols.gmt"
    ),
    **{f"{eid}_skin.bed.gz": f"{ROADMAP}/{eid}_15_coreMarks_mnemonics.bed.gz"
       for eid in ATLAS_IDS},
}
AUTOSOMES = {f"chr{i}" for i in range(1, 23)}
STABLE_ID = re.compile(r"^ENSG\d+")
METADATA = re.compile(r"(HGPS|WRN)_(\d+)_(L1_ASO|SCR|NT)_1")


def ensure_inputs(directory, download):
    rows = []
    for name, url in SOURCES.items():
        path = directory / name
        if not path.exists():
            if not download:
                raise FileNotFoundError(f"{path} is missing. Retrieve {url} or use --download.")
            temp = path.with_name(path.name + ".part")
            urlretrieve(url, temp)
            temp.replace(path)
        with path.open("rb") as handle:
            digest = hashlib.file_digest(handle, "sha256").hexdigest()
        rows.append({"file": name, "sha256": digest, "url": url})
    return pd.DataFrame(rows)


def annotation(path):
    records = []
    with gzip.open(path, "rt") as handle:
        for row in handle:
            if row.startswith("#"):
                continue
            fields = row.split("\t", 8)
            if fields[2] != "gene" or fields[0] not in AUTOSOMES:
                continue
            chrom, _, _, first, last, _, strand, _, info = fields
            attributes = dict(re.findall(r'(\w+) "([^"]+)"', info))
            if attributes.get("remap_status") != "full_contig":
                continue
            stable_id = STABLE_ID.match(attributes["gene_id"])[0]
            start = int(first) - 1
            end = int(last)
            records.append((stable_id, attributes["gene_name"], attributes["gene_type"],
                            chrom, start, end, start if strand == "+" else end - 1))
    data = pd.DataFrame(
        records, columns=["ensembl", "symbol", "biotype", "chromosome", "start", "end", "tss"]
    ).set_index("ensembl")
    return data.loc[~data.index.duplicated(keep=False)]


def classified_genes(genes, inputs):
    atlas_tss = pd.DataFrame(index=genes.index)
    atlas_body = pd.DataFrame(index=genes.index)
    for eid in ATLAS_IDS:
        records = pd.read_csv(
            inputs / f"{eid}_skin.bed.gz", sep="\t", header=None,
            names=["chromosome", "start", "end", "state"], dtype={"state": "category"}
        )
        het = records.loc[records.state == "9_Het"]
        for chrom, group in genes.groupby("chromosome"):
            regions = het.loc[het.chromosome == chrom].sort_values("start")
            starts = regions.start.to_numpy()
            ends = regions.end.to_numpy()
            prior_bases = np.r_[0, np.cumsum(ends - starts)]

            def bases_to(points):
                left = np.searchsorted(starts, points, side="right") - 1
                idx = np.maximum(0, left)
                bases = prior_bases[idx] + np.clip(points - starts[idx], 0, ends[idx] - starts[idx])
                return np.where(left >= 0, bases, 0)

            atlas_tss.loc[group.index, eid] = bases_to(group.tss + 1) - bases_to(group.tss)
            body_coverage = bases_to(group.end) - bases_to(group.start)
            atlas_body.loc[group.index, eid] = body_coverage / (group.end - group.start)
    assert atlas_tss.notna().all().all() and atlas_body.notna().all().all()
    return atlas_tss.astype(int), atlas_body


def read_expression(inputs, genes):
    raw = pd.read_csv(inputs / "aso_counts.tsv.gz", sep="\t", index_col="Geneid")
    counts = raw.drop(columns=["Chr", "Start", "End", "Strand", "Length"])
    positive = counts.loc[counts.gt(0).all(axis=1)]
    logged = np.log(positive)
    ratios = np.exp(logged.sub(logged.mean(axis=1), axis=0))
    factors = ratios.median(axis=0)
    factors /= np.exp(np.log(factors).mean())
    expression = np.log2(counts.div(factors, axis=1) + 1)
    panel = pd.DataFrame(
        [(name, *match.groups()) for name in counts if (match := METADATA.fullmatch(name))],
        columns=["sample", "disease", "line", "condition"]
    )
    baseline = panel.loc[panel.condition == "NT", "sample"].tolist()
    wt = [name for name in counts if name.startswith("WT_")]
    assert len(wt) == 3 and len(baseline) == 6 and len(panel) == 18
    eligible = counts[baseline + wt].ge(5).sum(axis=1).ge(3)
    retained = counts.index[eligible].intersection(genes.index)
    return expression, panel, wt, retained


def proliferation_score(expression, genes, inputs):
    terms = {"HALLMARK_E2F_TARGETS", "HALLMARK_G2M_CHECKPOINT"}
    members = set()
    for row in (inputs / "hallmark.gmt").read_text().splitlines():
        term, _, *symbols = row.split("\t")
        if term in terms:
            members.update(symbols)
    symbol_expression = expression.loc[expression.index.intersection(genes.index)].copy()
    symbol_expression.index = genes.loc[symbol_expression.index, "symbol"]
    symbol_expression = symbol_expression.groupby(level=0).mean().loc[
        lambda x: x.index.isin(members)
    ]
    sd = symbol_expression.std(axis=1)
    zmatrix = symbol_expression.loc[sd > 0].sub(symbol_expression.mean(axis=1), axis=0)
    zmatrix = zmatrix.div(sd, axis=0).dropna()
    return zmatrix.mean(axis=0), members


def match_targets(genes, targets, controls, control_count=3):
    rows = []
    for target in sorted(targets):
        target_info = genes.loc[target]
        allowed = genes.loc[controls]
        allowed = allowed.loc[(allowed.chromosome == target_info.chromosome)
                              & (allowed.biotype == target_info.biotype)]
        expression_gap = (allowed.baseline - target_info.baseline).abs()
        length_gap = (allowed.log_span - target_info.log_span).abs()
        distance = expression_gap + 0.25 * length_gap
        nearest = distance.sort_values(kind="stable").iloc[:control_count].index
        if len(nearest) < control_count:
            continue
        for control in nearest:
            rows.append((target, control, expression_gap[control], length_gap[control]))
    return pd.DataFrame(
        rows, columns=["heterochromatin_gene", "control_gene", "abs_wt_gap", "abs_log_span_gap"]
    )


def paired_differences(scores, panel):
    values = panel.assign(index_score=panel["sample"].map(scores))
    matrix = values.pivot(index=["disease", "line"], columns="condition", values="index_score")
    matrix.columns.name = None
    matrix["ASO_minus_SCR"] = matrix["L1_ASO"] - matrix["SCR"]
    matrix["ASO_minus_NT"] = matrix["L1_ASO"] - matrix["NT"]
    matrix["SCR_minus_NT"] = matrix["SCR"] - matrix["NT"]
    return matrix


def summary(values):
    x = values.to_numpy()
    observed = x.mean()
    errors = x.std(ddof=1) / np.sqrt(len(x))
    margin = t.ppf(0.975, len(x) - 1) * errors
    null = np.asarray(list(product([-1, 1], repeat=len(x)))) @ x / len(x)
    leave_out = [(np.delete(x, i)).mean() for i in range(len(x))]
    return {
        "donors": len(x), "mean": observed, "ci_low": observed - margin,
        "ci_high": observed + margin, "negative": int((x < 0).sum()),
        "negative_one_sided_p": (null <= observed + 1e-12).mean(),
        "two_sided_p": (np.abs(null) >= abs(observed) - 1e-12).mean(),
        "leave_one_min": min(leave_out), "leave_one_max": max(leave_out),
    }


def make_figure(pair_table, samples, out):
    fig, axes = plt.subplots(1, 2, figsize=(9.5, 4.35), layout="constrained")
    columns = ["SCR", "L1_ASO"]
    colors = {"HGPS": "#1c5b86", "WRN": "#a44c34"}
    for (disease, line), row in samples.iterrows():
        axes[0].plot([0, 1], row[columns], "o-", color=colors[disease], alpha=0.82)
    axes[0].set(xticks=[0, 1], xticklabels=["Scrambled ASO", "LINE-1 ASO"],
                ylabel="Proliferation signature (mean z-score)", title="A. Proliferation state")
    for disease, color in colors.items():
        axes[0].plot([], [], "o-", color=color, label=disease)
    axes[0].legend(frameon=False, loc="upper left")
    primary = pair_table.xs("TSS consensus (2 of 3)", level="analysis")
    labels = [f"{disease} {line}" for disease, line in primary.index]
    colors_points = [colors[disease] for disease, _ in primary.index]
    x = primary["ASO_minus_SCR"]
    axes[1].axvline(0, color="#555555", lw=1)
    axes[1].scatter(x, range(len(x)), color=colors_points, s=36)
    axes[1].set(yticks=range(len(x)), yticklabels=labels,
                xlabel="Treatment effect relative to matched genes\n(log₂ normalised expression difference)",
                title="B. Genes with heterochromatic promoters")
    axes[1].invert_yaxis()
    for ax in axes:
        ax.spines["right"].set_visible(False)
        ax.spines["top"].set_visible(False)
    fig.savefig(out / "donor_results.png", dpi=230)
    plt.close(fig)


def main():
    parser = argparse.ArgumentParser(description=__doc__)
    parser.add_argument("--inputs", type=Path, required=True)
    parser.add_argument("--output", type=Path, required=True)
    parser.add_argument("--download", action="store_true")
    args = parser.parse_args()
    args.inputs.mkdir(parents=True, exist_ok=True)
    args.output.mkdir(parents=True, exist_ok=True)
    manifest = ensure_inputs(args.inputs, args.download)
    manifest.to_csv(args.output / "inputs.tsv", sep="\t", index=False)

    genes = annotation(args.inputs / "gencode.v38lift37.gtf.gz")
    expression, panel, wt, retained = read_expression(args.inputs, genes)
    prolif, cycle_set = proliferation_score(expression, genes, args.inputs)
    kept = genes.loc[retained].copy()
    kept["baseline"] = expression.loc[retained, wt].mean(axis=1)
    kept["log_span"] = np.log2(kept.end - kept.start)
    kept = kept.loc[kept.biotype.eq("protein_coding") & ~kept.symbol.isin(cycle_set)]
    tss, body = classified_genes(kept, args.inputs)
    settings = [
        ("TSS consensus (2 of 3)", tss.sum(axis=1).ge(2), tss.sum(axis=1).eq(0)),
        ("TSS strict (3 of 3)", tss.sum(axis=1).eq(3), tss.sum(axis=1).eq(0)),
        ("Gene body consensus", body.ge(0.5).sum(axis=1).ge(2),
         body.max(axis=1).lt(0.1)),
    ]
    for eid in ATLAS_IDS:
        settings.append((f"TSS {eid}", tss[eid].eq(1), tss.sum(axis=1).eq(0)))

    output_rows = []
    per_donor = {}
    component_tables = {}
    match_tables = {}
    for name, target_mask, control_mask in settings:
        pairs = match_targets(
            kept, target_mask.index[target_mask], control_mask.index[control_mask]
        )
        targets = pairs["heterochromatin_gene"]
        controls = pairs["control_gene"]
        target_expression = expression.loc[targets].to_numpy()
        control_expression = expression.loc[controls].to_numpy()
        differential_expression = (target_expression - control_expression).mean(axis=0)
        index_scores = pd.Series(differential_expression, index=expression.columns)
        donors = paired_differences(index_scores, panel)
        per_donor[name] = donors
        component_tables[name] = pd.concat(
            {label: paired_differences(pd.Series(matrix.mean(axis=0), index=expression.columns), panel)
             for label, matrix in [("heterochromatin_genes", target_expression),
                                   ("matched_control_genes", control_expression)]},
            names=["component"]
        )
        match_tables[name] = pairs
        groups = [("All", donors), *list(donors.groupby(level="disease"))]
        for disease, group in groups:
            for comparison in ["ASO_minus_SCR", "ASO_minus_NT", "SCR_minus_NT"]:
                record = {
                    "analysis": name, "disease": disease, "comparison": comparison,
                    "targets": targets.nunique(), "unique_controls": controls.nunique(),
                    "median_abs_wt_gap": pairs.abs_wt_gap.median()
                }
                output_rows.append({**record, **summary(group[comparison])})

    prolif_pairs = paired_differences(prolif, panel)
    same_donor_gaps = (prolif_pairs["L1_ASO"] - prolif_pairs["SCR"]).abs()
    pooled_gap = prolif_pairs["L1_ASO"].min() - prolif_pairs["SCR"].max()
    balance = pd.DataFrame([{
        "scr_min": prolif_pairs["SCR"].min(), "scr_max": prolif_pairs["SCR"].max(),
        "aso_min": prolif_pairs["L1_ASO"].min(), "aso_max": prolif_pairs["L1_ASO"].max(),
        "gap_between_ranges": pooled_gap, "smallest_paired_absolute_gap": same_donor_gaps.min(),
        "mean_paired_increase": prolif_pairs["ASO_minus_SCR"].mean(),
        "matched_donor_pairs_within_0.2_units": int((same_donor_gaps <= 0.2).sum()),
    }])
    donor_table = pd.concat(per_donor, names=["analysis"])
    pd.DataFrame(output_rows).to_csv(args.output / "effects.tsv", sep="\t", index=False)
    donor_table.to_csv(args.output / "donor_scores.tsv", sep="\t")
    pd.concat(component_tables, names=["analysis"]).to_csv(
        args.output / "component_scores.tsv", sep="\t"
    )
    prolif_pairs.to_csv(args.output / "proliferation_scores.tsv", sep="\t")
    balance.to_csv(args.output / "proliferation_overlap.tsv", sep="\t", index=False)
    pd.concat(match_tables, names=["analysis"]).droplevel(1).to_csv(
        args.output / "matched_gene_sets.tsv", sep="\t"
    )
    make_figure(donor_table, prolif_pairs, args.output)


if __name__ == "__main__":
    main()
```
