## Supplementary figures and images for "Inflammatory expression scores fall and proliferation-associated scores rise after LINE-1 antisense treatment in progeroid fibroblasts"

### donor_results.png

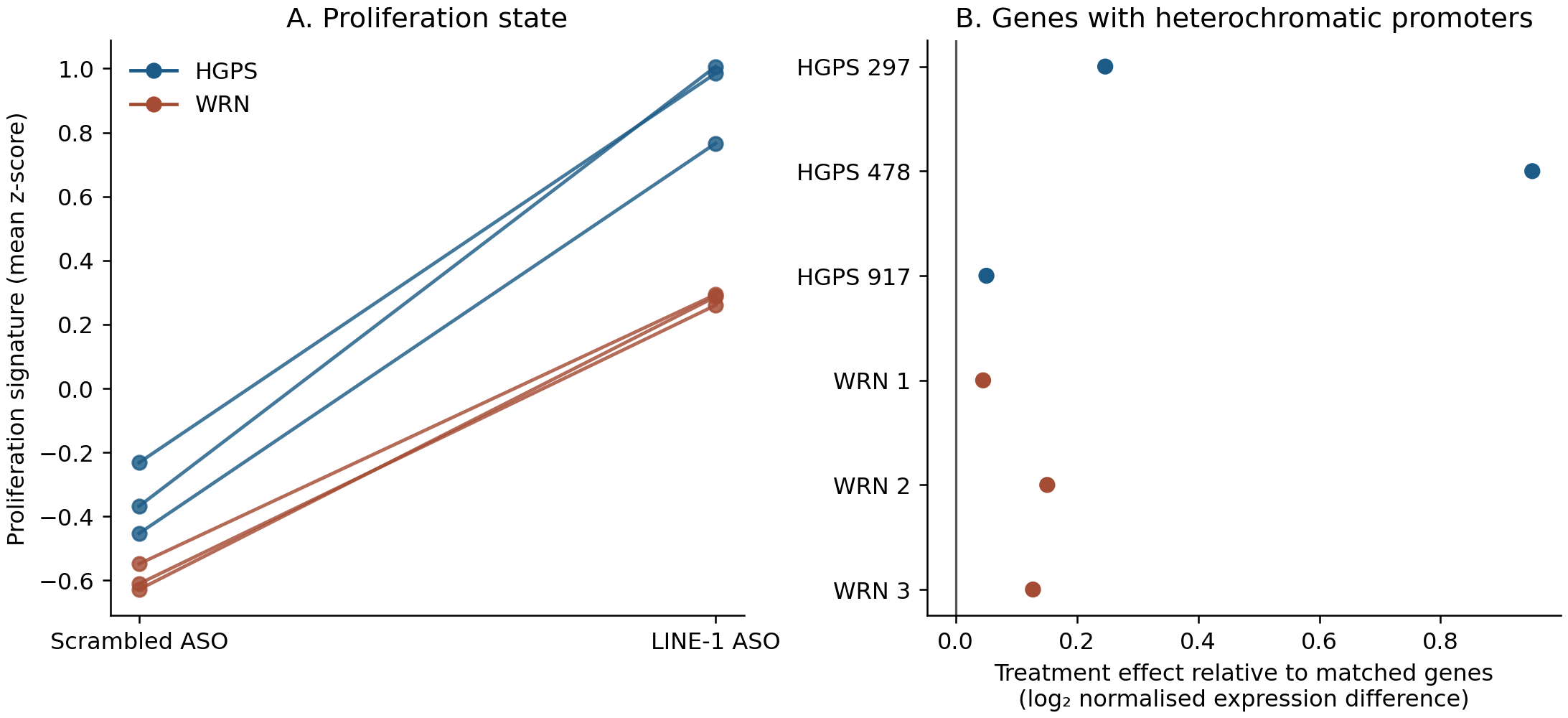

### Figure_1.png

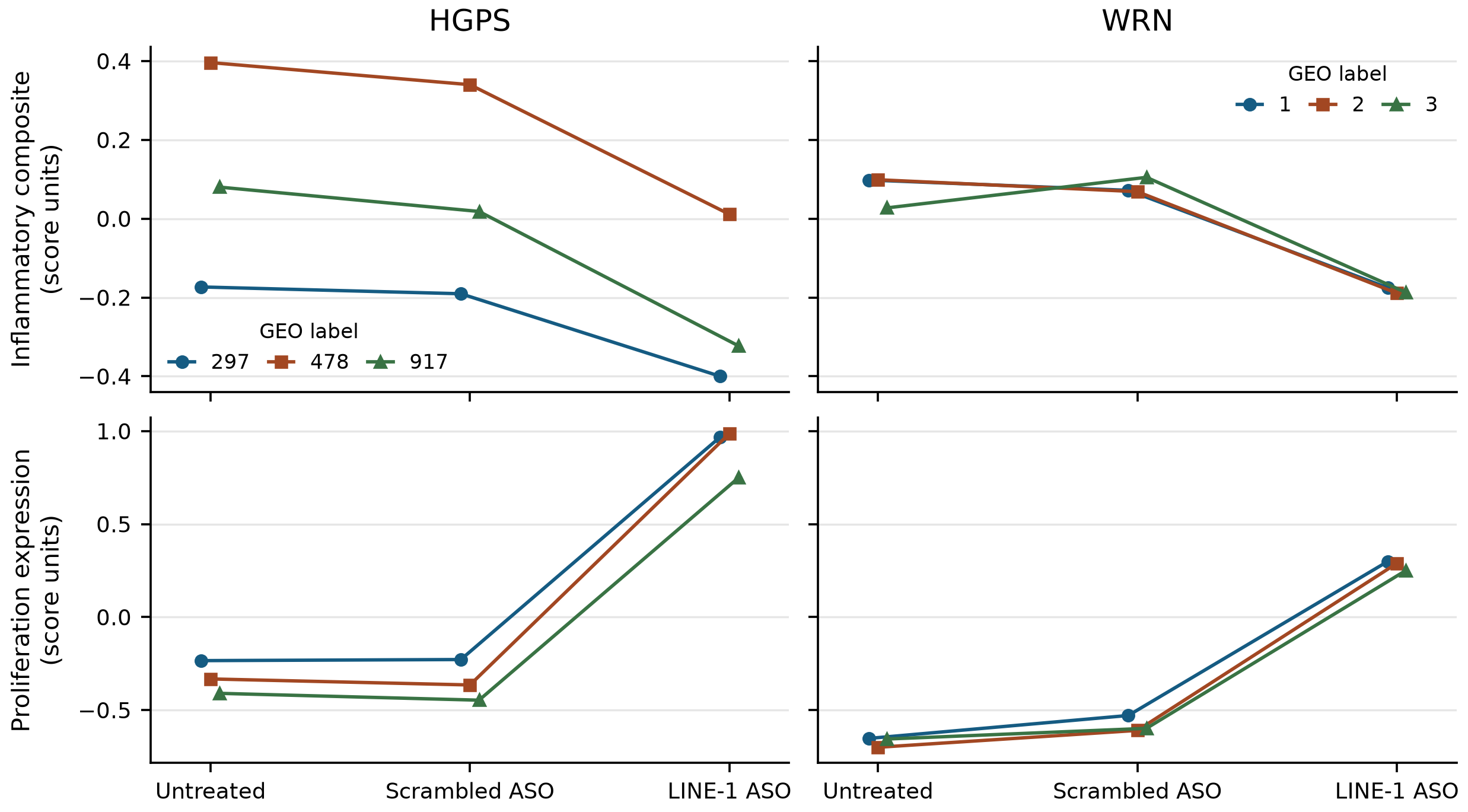

### Figure_2.png

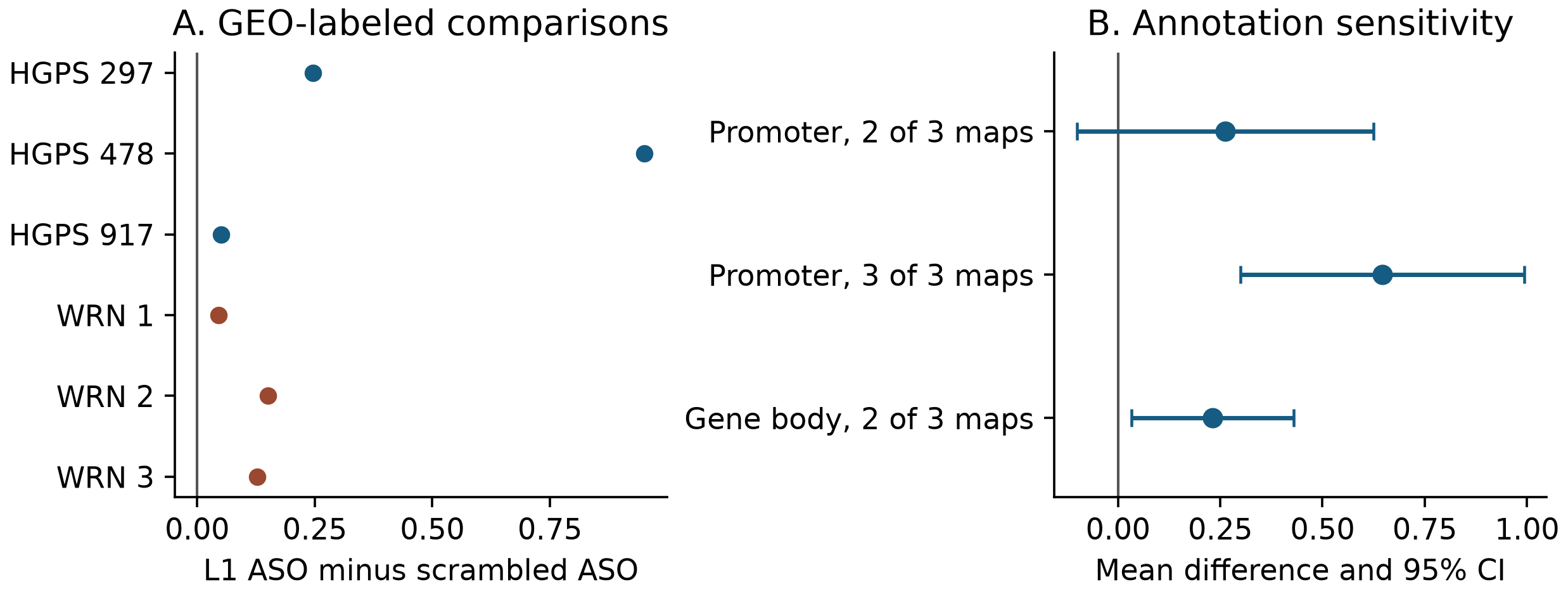

### Figure_3.png

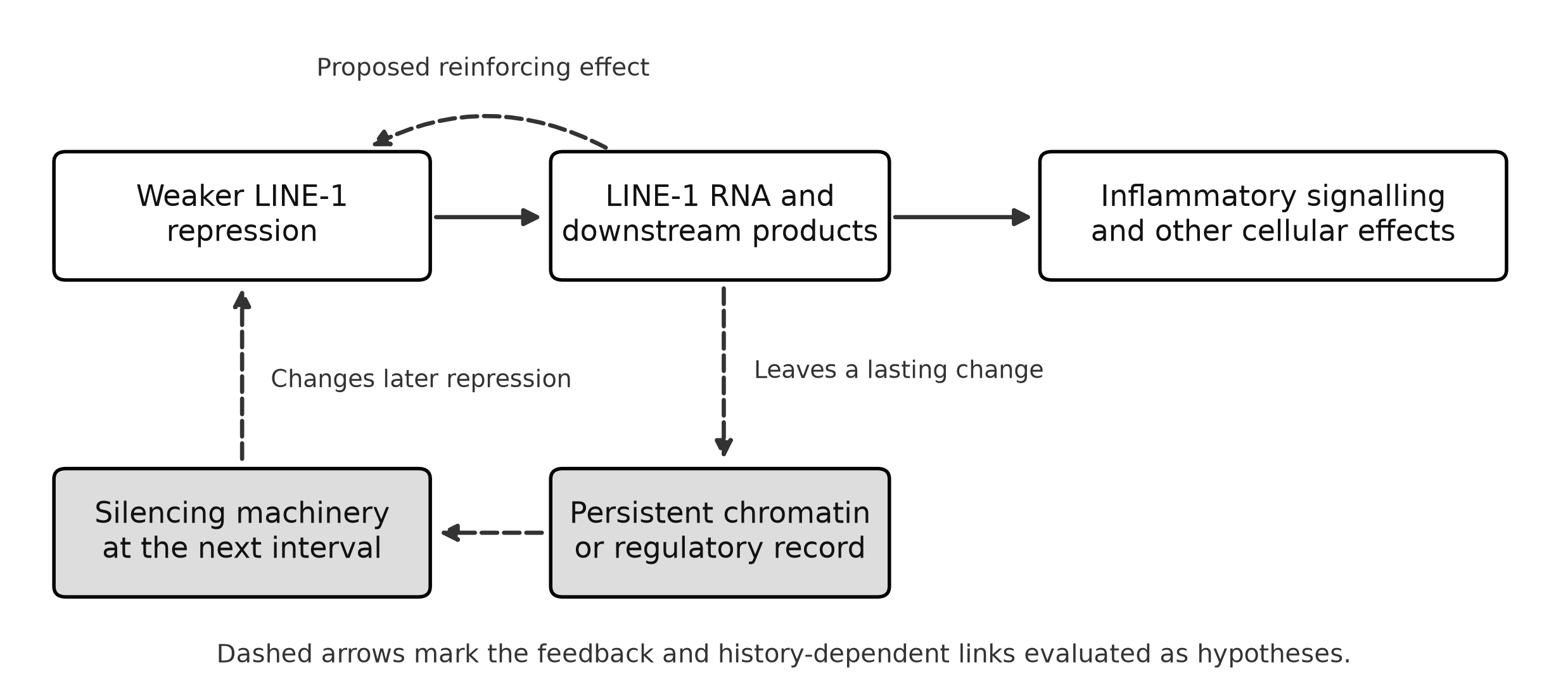
